# Oxford nanopore sequencing performs as well as illumina and qPCR for community analysis and species detection

**DOI:** 10.64898/2026.11.29.770063

**Authors:** Graham Sellers, Domino Joyce, Sara Peixoto, Jon Bolland

## Abstract

Biodiversity monitoring is increasingly using eDNA (environmental DNA) for species detection and community analysis. The use of cheap, portable Oxford Nanopore Technologies (ONT) has the potential to make these techniques more widely accessible, but studies directly comparing existing (Illumina) short read sequencing with nanopore sequencing are lacking and workflows more complicated. In this study we reanalysed existing samples by ONT sequencing and compared efficacy with qPCR for species detection of invasive and endangered species. We also repeated community analysis from a number of fenland water samples, developing a workflow equivalent to that used in Illumina, and finding that ONT sequencing performs as well as Illumina. Overall, we discuss the flexibility, reliability and scalability of ONT, predicting that it could open up the possibility of simple low-cost spot-testing for species of interest. It could also be used as a direct plug-in replacement for many metabarcoding assays previously performed on a MiSeq.

## Introduction

Biodiversity monitoring has been transformed in the last decade by the application of biotechnology to detect small pieces of DNA that an organism leaves in its environment - termed environmental DNA (eDNA). Detecting eDNA is non-invasive and now regularly used for biodiversity monitoring. It is more effective at detecting elusive species than established invasive surveying techniques in both aquatic (Hänfling *et al*., 2016; Pont *et al*., 2018; Lawson Handley *et al*., 2019; Pukk *et al*., 2021) and terrestrial environments (Hunter *et al*., 2015; Allen *et al*., 2021; Cowgill *et al*., 2025), and its utility has included community composition (Keck *et al*., 2022), detection of invasive species (Fonseca *et al*., 2023), food and wildlife trade (Prasetyo *et al*., 2023) and wildlife forensics (LeClair, Chatfield and Kinnison, 2025).

Environmental DNA analysis can be grouped into two widely used methods: quantitative PCR (qPCR) and metabarcoding. DNA is extracted from the environmental sample, and then qPCR uses species-specific markers designed to detect the presence of only a single target species, whereas metabarcoding uses High-Throughput-Sequencing (HTS) technology and allows for the characterisation of biological communities from an eDNA sample. This relies on the design of primer pairs that anneal to conserved regions of the mitochondrial DNA, and amplify short stretches of DNA that when sequenced, can distinguish between taxa. Typically, HTS is carried out on an Illumina short-read sequencing platform, which can reliably sequence ∼300 bp. It uses combinations of short 8 bp tags added to PCR primers in combinations that can bioinformatically identify individual samples after pooling, and requires removal of artefactual sequences that are a result of “tag-jumping” (Schnell, Bohmann and Gilbert, 2015).

In the northern hemisphere, eDNA studies have significantly advanced conservation (Altermatt *et al*., 2025), but since the world’s biodiversity hotspots often overlap with regions of low economic development, this technological revolution has been neglected in the areas where it would be most useful, because of the requirement for expensive and extensive laboratory and DNA sequencing equipment. For this reason, attention is turning to the feasibility of portable sequencing technologies such as Oxford Nanopore Technologies (ONT) ((Gygax *et al*., 2025)). ONT also has the potential to improve taxonomic identification because it can reliably sequence longer fragments of DNA which persist in the environment (Doorenspleet *et al*., 2025). These are known to improve assignment (Zhang, Zhao and Yao, 2020), and could also provide within species genetic diversity estimates, a component of eDNA studies which is so far lacking. Improved ONT sequencing chemistry and software mean that simpler, streamlined workflows using taxa-specific markers are now feasible (Riaz *et al*., 2011; Leray *et al*., 2013; Kelly *et al*., 2014; Miya *et al*., 2015; Elbrecht and Leese, 2017; Ushio *et al*., 2017; Leese *et al*., 2021), but good evidence that data are comparable to eDNA studies using standard HTS technologies is required. In this paper, we directly compared sequencing quality of MiSeq vs ONT, then we used DNA extracts from existing studies published using standard techniques, and reanalyze with ONT. We first compare species detection using qPCR, Illumina and ONT metabarcoding. We then compare freshwater community analysis, carried out with both Illumina and ONT metabarcoding. Both studies show that ONT is a reliable alternative to Illumina sequencing for eDNA studies.

## Methods

### ONT metabarcoding

Although there are existing workflows for ONT metabarcoding (Doorenspleet *et al*., 2025; Gygax *et al*., 2025), we aimed to create a workflow that would be similar to established Illumina MiSeq protocols used previously in these studies.

### Library preparation

We developed a tagged metabarcoding workflow based on that of (Kitson *et al*., 2019), modified to better suit ONT sequencing kits. Multiplex Identification (MID) tags (unique 13-nucleotide sequences) were incorporated to the 5’ end of the forward primer. 24 MID tags were used, allowing for libraries to be constructed of up to 24 samples (including controls) to be labelled with a unique forward primer. Reverse primers remain untagged as ONT sequencing is not paired-end, so a single MID tag can be used to identify a sequencing read successfully. ONT sequencing preparation consisted of a triplicate PCR per sample and any further library multiplexing was achieved with the Native Barcoding Kit (SQK-NBD114.24) or Ligation Sequencing Kit (SQK-LSK114) if not required.

### Basecalling and demultiplexing

POD5 files were basecalled with *Dorado basecaller* (Oxford Nanopore Technologies Ltd., UK) (https://github.com/nanoporetech/dorado), using the super-accurate basecaller (SUP). Where libraries were multiplexed, *Dorado demux* was used to demultiplex them. Final libraries were output in fastq format. Library sequence reads were then further demultiplexed to individual samples using a custom Python script.

### Taxonomic assignment

*Tapirs_ONT*, a reproducible bioinformatics workflow, was created for taxonomic assignment of demultiplexed sequencing reads (https://github.com/Graham-Sellers/Tapirs_ONT.git). *Tapirs_ONT* uses the *Snakemake* workflow manager (Köster and Rahmann, 2012) and a *conda* virtual environment to ensure software compatibility. It was designed with access to adjustable parameters to allow for customisation at each analysis step. In short, quality control of raw demultiplexed reads is performed using *chopper* (De Coster and Rademakers, 2023). Primers are detected and removed using a custom *Python* script. Reads are clustered and denoised with *VSEARCH* (Rognes *et al*., 2016). Options for *BLAST* (Zhang *et al*., 2000), *Kraken 2* (Wood, Lu and Langmead, 2019) and *Minimap2* (Li, 2018) are included for taxonomic assignment. Taxonomic identity is determined using a custom majority lowest common ancestor (MLCA) approach for *BLAST* and *Minimap2* assignments. All ONT data in this study was analysed with *Tapirs_ONT*. For brevity, only taxonomic assignment methods are stated here and more indepth parameters for each analysis can be found in the Supplementary Information.

### Sequencing quality

ONT sequencing data quality was evaluated in two comparisons to Illumina data. Raw sequencing quality over read length for Illumina MiSeq forward and reverse reads of a ∼250 bp eDNA assay and ONT MinION reads of a ∼3,000 bp PCR amplicon were compared. Per-base phred scores were visualised for the first 1000 reads for both Illumina and ONT data. Sequencing accuracy was compared for a ∼106 bp fragment of the mitochondrial 12S ribosomal RNA (rRNA) region in vertebrates (Riaz *et al*., 2011; Kelly *et al*., 2014) for Illumina MiSeq and ONT data using a positive control species, eastern happy cichlid (*Astatotilapia calliptera*). The data was quality controlled for reads with mean phred scores of ≥ Q30 for Illumina and ≥ Q12 for ONT and had primer sequences removed. The first 24 reads were aligned with Mafft (Katoh and Standley, 2013) for visualisation of sequencing accuracy.

### Comparison with qPCR for species detection

We compared ONT sequencing to qPCR for detecting species of interest in two ecological contexts, using two previous datasets.

#### Invasive species detection: quagga mussel

Samples from three sites at Wraysbury River, Berkshire, England, collected and analysed by (Blackman *et al*., 2020) were used for ONT sequencing to test for species detection of the quagga mussel (*Dreissena bugensis*). All sites (Wraysbury Weir, Wraysbury Bridge and Wraysbury Gardens) were downstream of the source population in Wraysbury Reservoir and had different observed densities of quagga mussel present. These samples were previously analysed with both metabarcoding and qPCR to detect the presence of quagga mussels. For maximum data yield, samples were sequencing on the standard ONT MinION flow cell. Due to a lack of DNA template remaining in some samples, only 24 were used. To better utilise the platform’s long-read capabilities we used a universal DNA barcoding marker that amplifies ∼650 bp of the mitochondrial cytochrome c oxidase subunit I (COI) (Folmer *et al*., 1994). This marker forms the larger region around the shorter ∼313 bp marker (Leray *et al*., 2013) used for metabarcoding in Blackman et al. (2020). Taxonomic assignment of ONT sequencing data was performed with *BLASTn* against the entire NCBI nt database. To preserve the diversity of species following taxonomic assignment a minimum threshold of 20 reads was applied for a species to be detected in a given sample. Results were directly compared for quagga mussel presence/absence to the findings of the previous study.

Additionally, to highlight the flexibility of ONT scalable sequencing, we simultaneously ran three separate metabarcoding assays on a Flongle flow cell. Using the vertebrate-specific marker (Riaz *et al*., 2011; Kelly *et al*., 2014), a more targeted invertebrate-specific marker (Leese *et al*., 2021) and a Veneridae-mussel-specific marker (Prié *et al*., 2021). This generated community data for vertebrates, invertebrates and mussel species present - in particular quagga mussels. Of the 24 samples used initially from the Blackman *et al*. (2020) study, eight were selected for sequencing, four from both Wraysbury Bridge and Wraysbury Gardens. As above, the results were compared to the previous study for quagga mussel detection and the practicality for this kind of multi-assay approach were considered.

### Protected species detection: European eel

The European eel (*Anguilla anguilla*) is a species of conservation concern (Pike et al. 2020), and its protection is mandated by regulations, particularly concerning infrastructure development in aquatic environments. European eel detection was undertaken at Manvers Lake, an artificial freshwater body located in South Yorkshire, England. Samples were collected from 10 locations from within the lake and one from the River Dearne upstream of the confluence with the lake’s outfall. Water samples were collected and processed following established eDNA protocols developed at the University of Hull (see Supplementary Information for details). A species-specific *A. anguilla* qPCR assay (Weldon *et al*., 2020) was used to determine the species presence. Assays were run with 6 replicates and a sample was considered positive if it reached or exceeded the amplification threshold (C_t_) in one or more of the six replicates. ONT sequencing was performed on the samples using the vertebrate-specific markers (Riaz *et al*., 2011; Kelly *et al*., 2014). The 11 samples, plus controls, were sequenced on an ONT MinION flow cell. To ascertain any benefits of sequencing time to read output, the samples were first sequenced for a period of 17 hours. The remains of the sequencing library were left in the flow cell and restarted as a separate run for a further 72 hours. Taxonomic assignment was performed with *Minimap2* against a curated UK vertebrate database. Following taxonomic assignment a noise threshold of 0.1% of total reads per sample was applied to remove low frequency reads.

### Comparison with short read sequencing for community analysis

A total of six water samples from the East Anglian Fenland, England, that had previously been analysed with Illumina MiSeq metabarcoding sequencing (Monaghan *et al*., 2026), were selected for ONT sequencing on the smaller ONT Flongle flow cell. Samples that represented the varied vertebrate communities detected across the Fens waterways were chosen: BOH07, FIF07, GRB07, LAR06, NAR07 and RIE06. As a direct comparison of ONT to the metabarcoding already performed on these samples, the same short vertebrate-specific marker, that amplifies ∼106 bp in fish species, was used (Riaz *et al*., 2011; Kelly *et al*., 2014). Taxonomic assignment of ONT sequencing data was performed with BLASTn, *Minimap2* and Kraken 2 against the same curated UK vertebrate database as the original MiSeq data. Following taxonomic assignment a noise threshold of 0.1% of total reads per sample was applied to remove low frequency reads (Hänfling *et al*., 2016). This was applied to all taxonomic assignment outputs, including those from the original MiSeq analysis. Differences between the vertebrate community data generated by ONT MinION and MiSeq metabarcoding were visualised with principal coordinates analysis (PCoA) ordination, based on Bray-Curtis dissimilarities.

## Results

MiSeq data had a consistent high quality (low error rate) that declined sharply toward the end of each read’s sequencing cycles. MiSeq data is paired-end and read 2 (the reverse read) is lower quality than read 1 (the forward read) with quality declining earlier in the read cycles (Figure 1). MiSeq sequencing data accuracy was, again, consistent with much fewer errors such as substitutions, insertions or deletions when aligned than that of ONT data (Figure 2). MiSeq reverse reads showed a pronounced decline in accuracy toward the read end. Even after quality control, ONT reads had greater range in quality than Illumina MiSeq data (Figure 1), however, the error rates were consistent across the entire length with no decline toward the read end.

**Figure 1.**
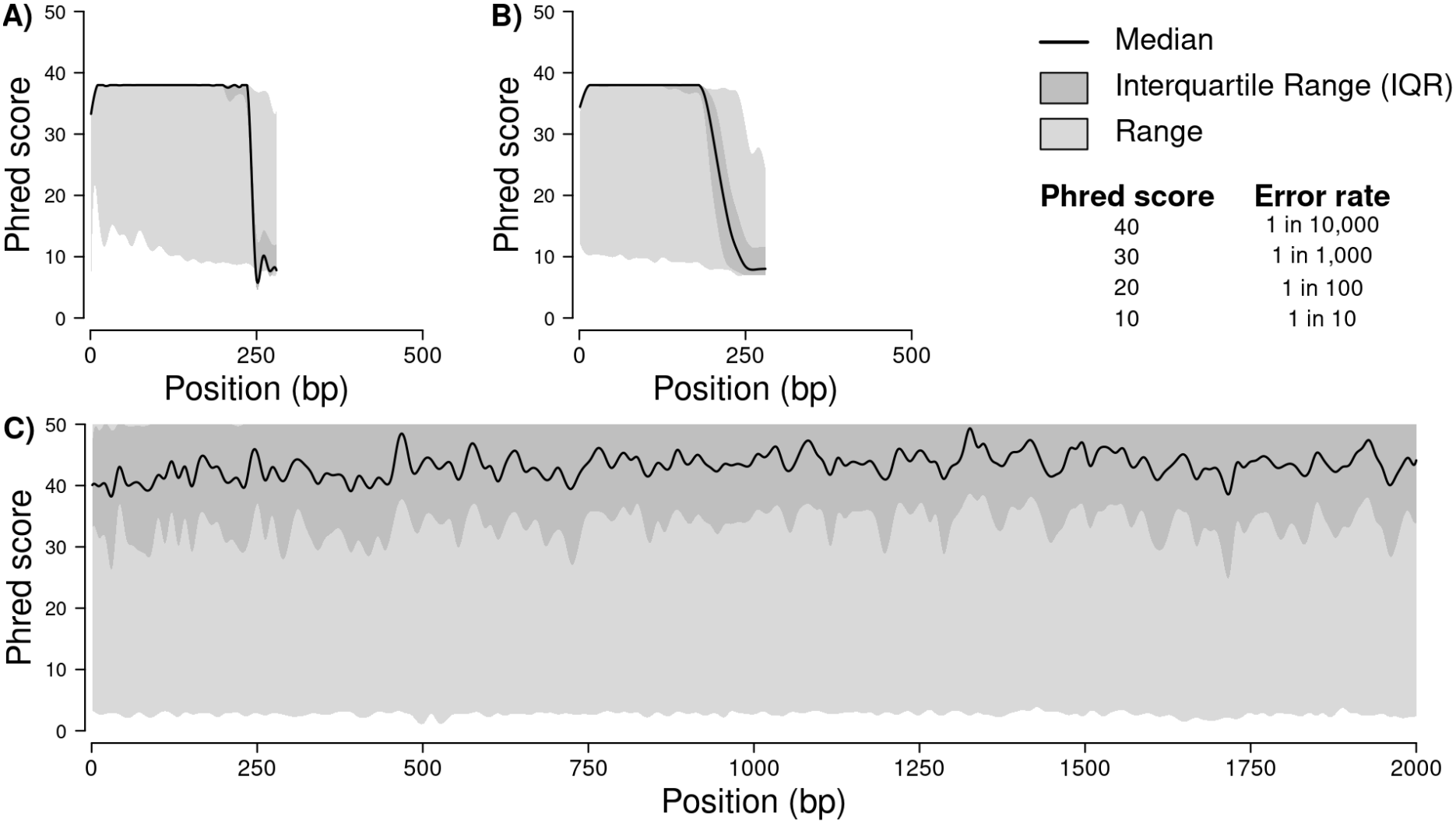
Per-base quality of Illumina MiSeq and ONT MinION sequencing data across read length. Shown are average base quality scores for 1000 reads of MiSeq paired-end forward (A) and reverse (B) reads and ONT long read data (C). ONT read length truncated to 2,000 bp for comparative purposes.

**Figure 2.**
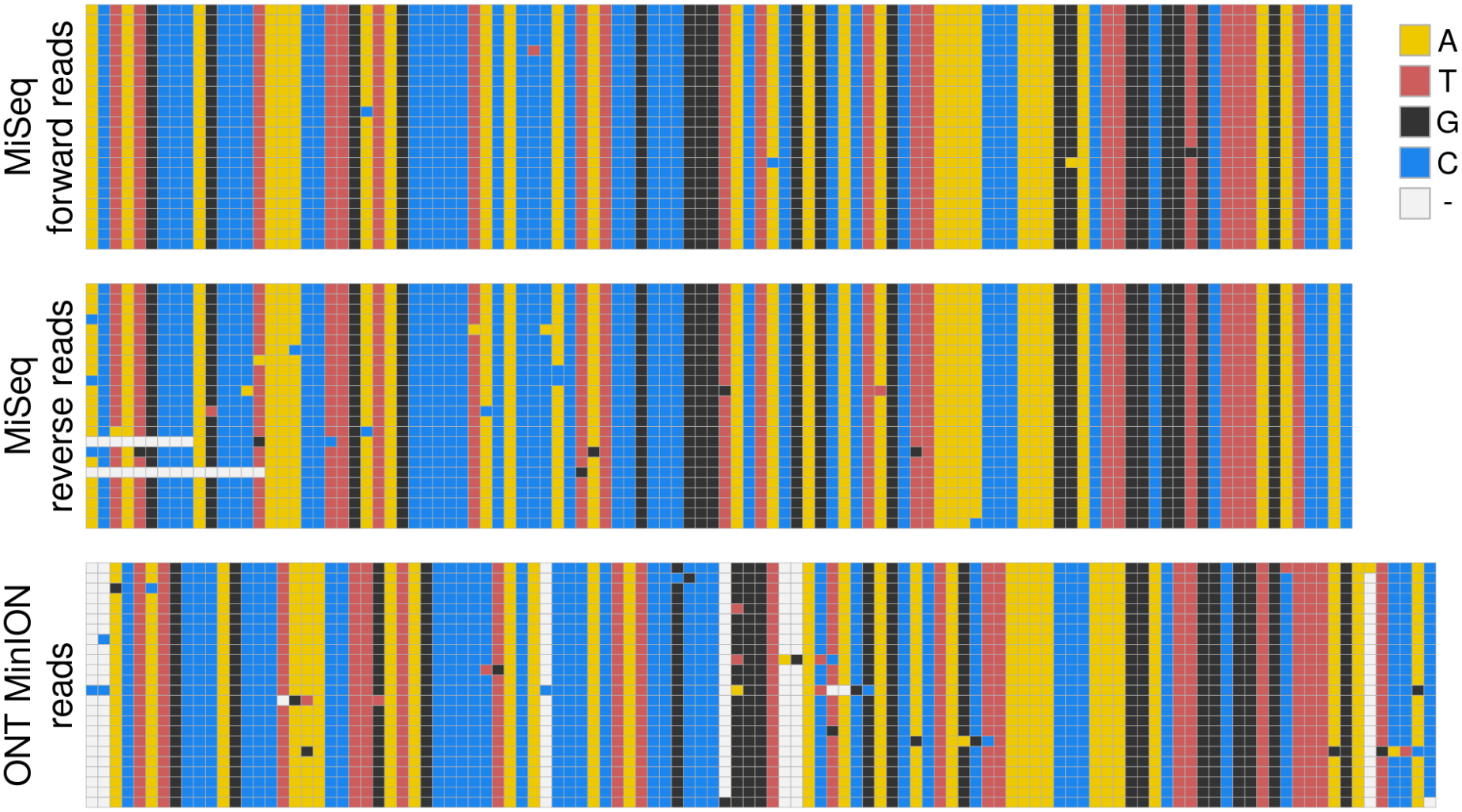
Read accuracy for Illumina MiSeq and ONT MinION sequencing data. The first 24 quality controlled reads of the same 106 bp fragment sequenced on MiSeq and ONT platforms are aligned. MiSeq reverse reads are reverse-complemented.

### Invasive species detection: Quagga mussel study, Wraysbury River

ONT MinION sequencing of the Folmer COI region generated 10.7 million raw reads of which 8.9 million were demultiplexed to sample, of which 3.8 million reads were used for *BLASTn* taxonomic assignment. Approximately 77% of reads were successfully assigned to a taxon. After applying read count thresholds, 246 OTUs were detected in the ONT data with 50% of the reads assigned to OTUs within the phylum Bacillariophyta: diatoms. Despite the known presence of vertebrates in the samples none were detected with the universal COI marker. The ONT metabarcoding assay used in this study detected quagga mussel DNA in all but 1 sample: Wraysbury Gardens 4a. This single sample was 2700m downstream of the source reservoir with low observed quagga density. This detected more positive sites than the MiSeq metabarcoding from Blackman et al. (2020) and better reflected the detection rate of their qPCR results (Table 1).

**Table 1.**
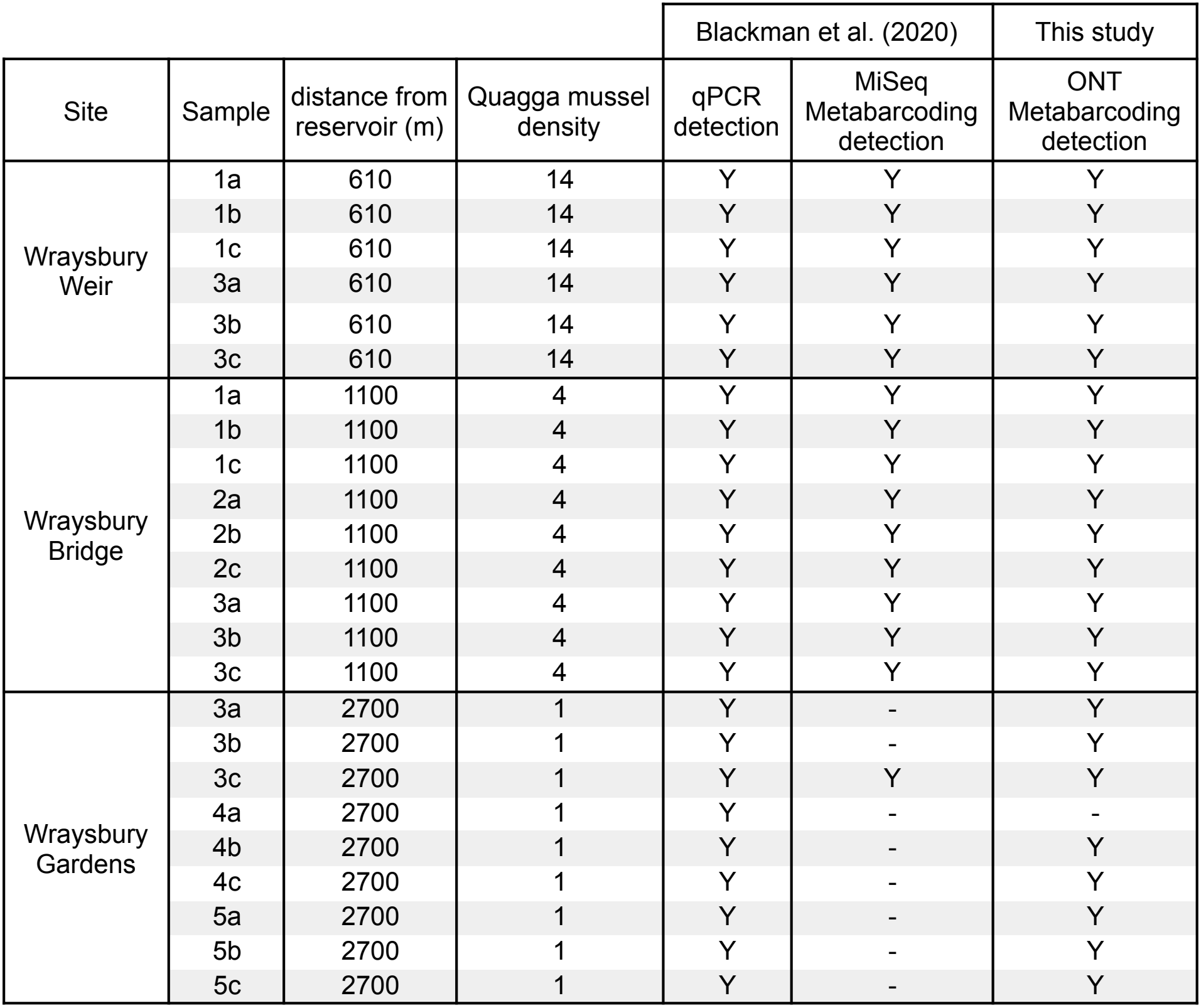
Quagga mussel detection from metabarcoding and qPCR of samples collected from Wraysbury River. Shown are the results for MiSeq metabarcoding (with the Leray 313bp mini-barcode) and qPCR from Blackman et al. (2020) compared to the ONT metabarcoding results (generated with the full ∼650 bp standard barcode assay) from this study.

ONT sequencing on a single Flongle flow cell generated 72,099, 147,574 and 74,666 raw reads for Kelly, Leese and Prié metabarcoding assays respectively. After demultiplexing to sample, all had sufficient read depth (Kelly: 60,857, Leese: 126,216, Prié: 63,516) to generate reliable community data for vertebrates (fish, amphibians, birds and mammals) and invertebrates (Figure 3). Quagga mussel presence was successfully detected in each sample using the Prié *Veneridae*-specific marker. The number of reads assigned to quagga mussels declined with distance from the reservoir (Figure 3B).

**Figure 3.**
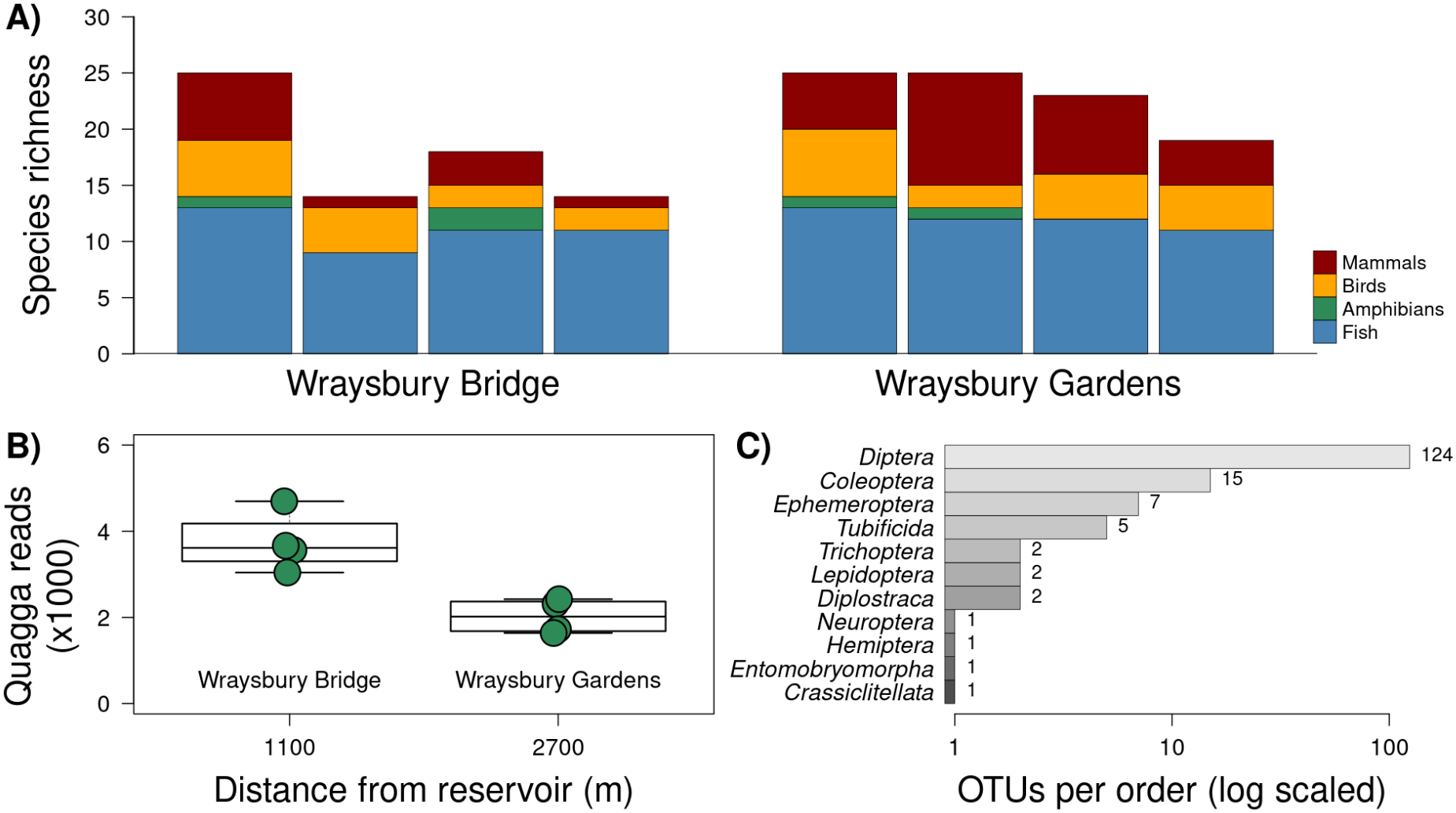
Basic metrics generated from vertebrate, invertebrate and *Veneridae* specific metabarcoding assays of samples from two sites on Wraysbury River. All assays were sequenced simultaneously on the same ONT Flongle flow cell. Shown are vertebrate species richness for samples at Wraysbury Bridge and Wraysbury Gardens (A), Quagga mussel read counts at site distance from Wraysbury Reservoir (B) and invertebrate OTUs detected per order across both sites (C).

### Protected species detection: European eel

ONT MinION sequencing generated 27.6 million reads over both runs (run 1: 16,036,713, run 2: 11,578,679), 17.9 million reads (run 1: 10,527,481, run 2: 7,387,293) were demultiplexing to sample and 10.3 million (run 1: 6,267,242, run 2: 4,031,687) used for taxonomic assignment. A total of 46 vertebrate species were identified (Figure 4), including European eel. No species were found in the second run that were not already present in the first. The species-specific qPCR assay detected European eel in 6 of the 11 samples analysed from Manvers Lake (Figure 4). ONT metabarcoding had 4 samples with European eel reads present. All positive metabarcoding results were also qPCR positive for European eel, indicating no false positives were detected. European eel detection rate was not improved with the second run with the same 4 samples being positive after read thresholds were applied.

**Figure 4.**
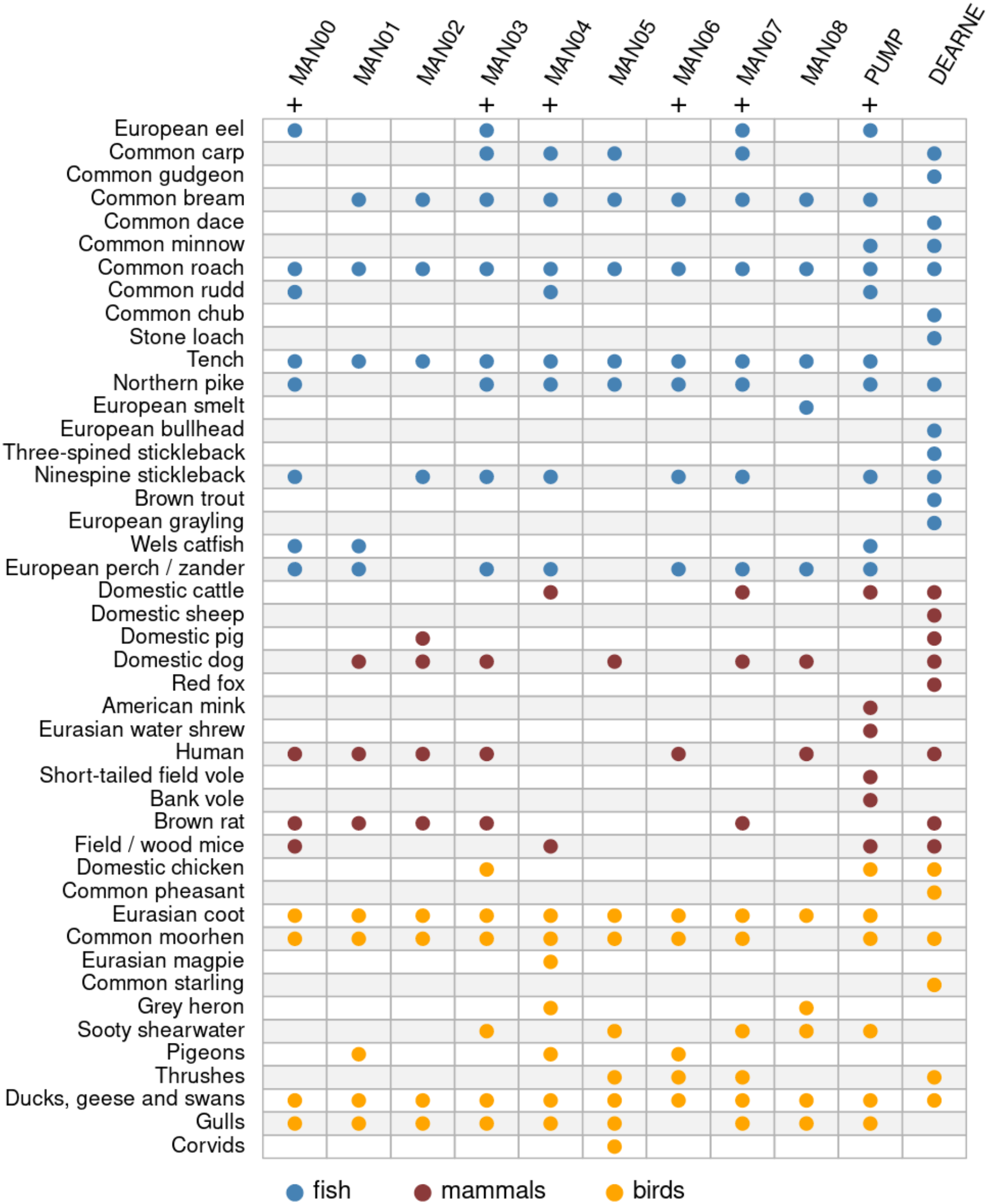
Species detected from eDNA metabarcoding of Manvers Lake. Shown are fish (blue), mammal (red) and bird (gold) species detected in the 10 lake sample sites and the adjacent site in the River Dearne. Sites marked with ‘+’ indicate positive European eel qPCR detection.

### Compared to short read sequencing for community analysis

Six locations in the East Anglian fens were sampled, with ONT data analysed with *BLASTn, Kraken 2* and *Minimap2* and compared to the original MiSeq dataset analysed with *BLASTn*. ONT Flongle sequencing generated 510,141 thousand raw reads, 376,194 thousand used for taxonomic assignment. The ONT Flongle flow cell generated similar average read depths as the MiSeq for the six samples sequenced with the 106 bp vertebrate assay; 58,000 and 82,000 respectively. Approximately 94% of ONT sample reads were successfully assigned in comparison to the 99% of MiSeq reads. Principal Coordinates Analysis (PCoA) revealed highly similar community structures between ONT and MiSeq metabarcoding datasets (Figure 5A) with similar community compositions to the original MiSeq data (Figure 5B).

**Figure 5.**
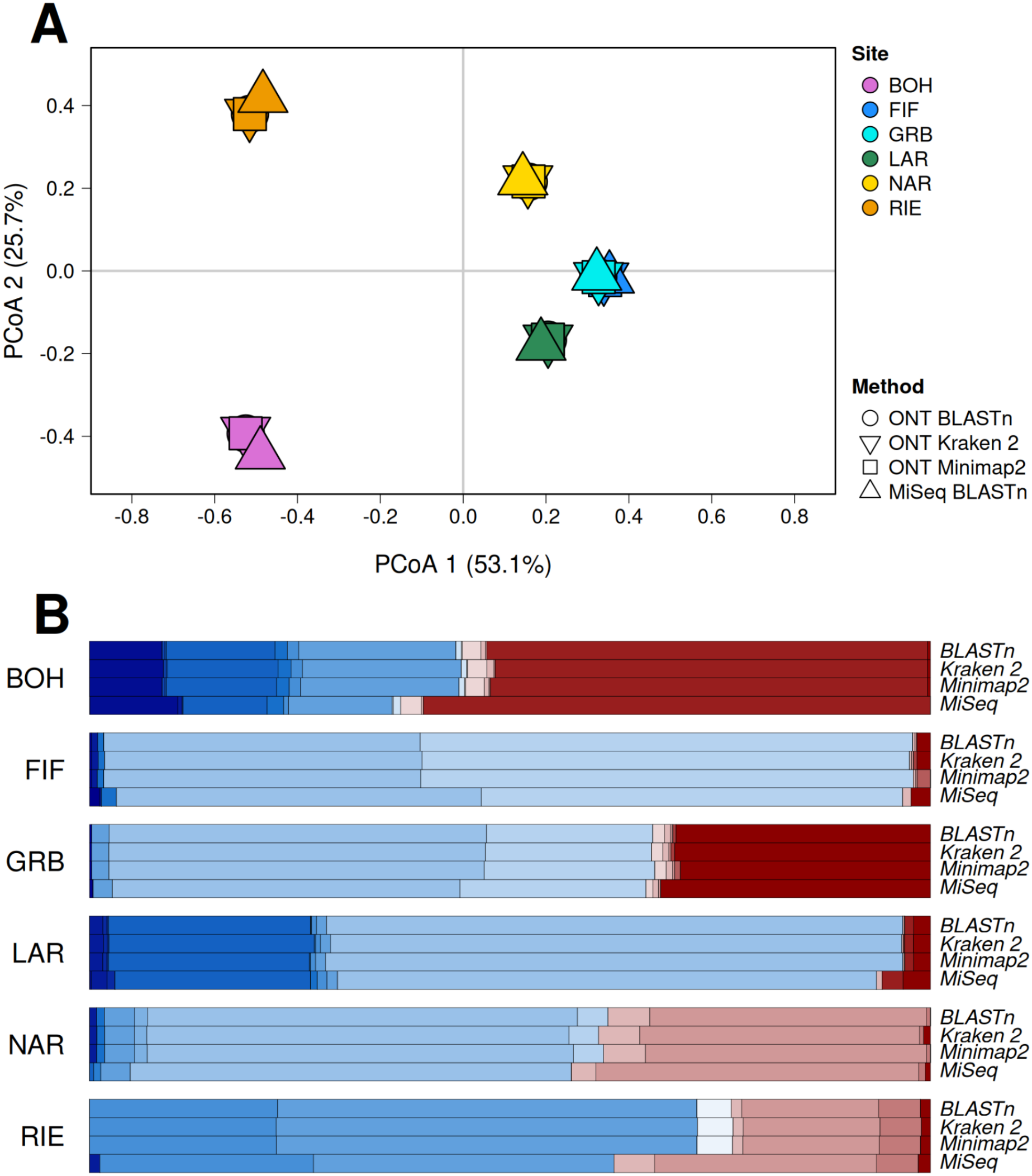
Community analysis of Illumina MiSeq and ONT metabarcoding data of six East Anglian Fenland sites. ONT data analysed with *BLASTn, Kraken 2* and *Minimap2* and compared to original MiSeq data analysed with *BLASTn*. Principal Coordinates Analysis (PCoA) ordination, based on Bray-Curtis dissimilarities for vertebrate community composition estimates generated from the different methods per site (A). Vertebrate OTU community composition estimates generated from the different methods per site (B).

## Discussion

Here we demonstrated that ONT metabarcoding is a viable method for UK eDNA biodiversity monitoring. It successfully generated comparable community data and detected target species, Quagga mussels and European eels, as reliably as established Illumina sequencing and qPCR. Our ONT metabarcoding workflow is simple to implement and will be familiar to existing Illumina users.

### Species detection

ONT metabarcoding successfully detected European eel in Manvers Lake though it was not as sensitive as qPCR even with increased read depth. We also detected Quagga mussel successfully in all but one sample using ONT sequencing, outperforming Illumina sequencing. This is to be expected as metabarcoding is shown to be less effective than qPCR for targeted single species detection (Harper et al. 2018). Nevertheless, the taxa detected in Manvers lake and adjacent river Dearne gave a more complete view of vertebrate species present, including the non-native wels catfish and the endangered European smelt (used as fishing bait). qPCR assays are typically likely to be more cost effective, but regardless of sequencing platform used, this highlights the use of metabarcoding for diversity monitoring, with rare species detection an additional benefit rather than the main purpose. See supplementary information for setup cost comparison.

### Community analysis

Despite sequencing quality being slightly lower using current ONT, our bioinformatics workflow, *Tapirs_ONT*, deals with this noise and is simple to customise to fit requirements. Identity based clustering and denoising (*VSEARCH*) handle the noise effectively and all the settings are adjustable. By default the workflow removes clusters represented by less than three sequences, this is stringent but greatly reduces the amount of error at the cost of reads used for taxonomic assignment. The inclusion of three different and selectable methods for taxonomic assignment (*BLASTn, Kraken 2* and *Minimap2*) gives options and potential for implementing a “voting consensus” approach, more often used in metagenomics (e.g. (Metwally *et al*., 2016). Community analysis was replicated successfully using ONT.

### ONT effectiveness, scalability and flexibility

Sequencing depth is important when dealing with community data. The more reads sequenced the greater the chance of detecting rare, low abundance species in a sample. ONT metabarcoding generated sufficient read depths per sample for community data across all comparisons in this study, even with 24 samples on a Flongle flow cell (Figure 2). The MinION flow cell sequencing generated more than six million reads for a ∼650 bp marker. Unlike Illumina sequencing technology, ONT output is measured in bases not reads, so, when using shorter markers commonly used for eDNA, the number of reads generated would be much higher.

ONT has no upper limit to read length for sequencing so theoretically any marker can be used. Multiple assays can be run in parallel on the same flow cell without compromise. Importantly, ONT sequencing is real-time, so data can be used immediately for downstream analysis while the data is still being generated. This is in contrast to the MiSeq where data becomes available only after the sequencing is completed.

The addition of MID tags on primers can cause issues for Illumina library preparation using degenerate primers e.g. (Leray *et al*., 2013; Leese *et al*., 2021). The tag and the essential Illumina pre-adapter increases the complexity of PCR reaction such that it fails even when using a dedicated master mix, such as Multiplex PCR Plus Kit (QIAGEN, Hilden, Germany). Using the ONT library preparation method in the current study simplifies the oligos required with only an extra 13 bases added (the MID tag) to the forward primer, allowing successful PCR using the Multiplex PCR Plus Kit.

### Marker specificity

Using broad-range markers for metabarcoding, such as Folmer et al. (1994) and minibarcode assay of Leray et al. (2013) can lead to non-target amplifications. ONT sequencing of the 24 Quagga samples with the standard barcode assay (Folmer et al., 1994) achieved 77% successful taxonomic assignment (50% of which was assigned to diatoms) compared to 28% for Blackman et al. (2020). This suggests at least 70% of all DNA sequenced was from organisms that were not of interest to the study or not represented in the study reference database and the data technically wasted. Using the more invertebrate-specific markers of Leese et al. (2021) and Veneridae-specific markers of Prié et al. (2021) resulted in less non-target assignments and increased the efficiency of the assays.

### ONT flow cell reliability

Unlike the Illumina platforms, ONT MinION flow cells (not Flongle flow cells) have the option to be refreshed and reused with a Flow Cell Wash Kit (EXP-WSH004). From our experience this does not successfully refresh a flow cell that had all its pores exhausted during a sequencing run. It does, however, allow a user to sequence a small number of samples for a reduced time, wash the flow cell and have it available for a second run or more. Each time this is performed it gives diminishing returns on the number of pores refreshed. It is worth noting that ∼0.1% of any previously loaded sample may contaminate subsequent runs (Oxford Nanopore Technologies Ltd., UK). To combat this we recommend using different library preparation barcodes from the Native Barcoding Kit (SQK-NBD114.24) or changing primer MID tags if using the Ligation Sequencing Kit (SQK-LSK114).

In this study we generated data on both MinION and Flongle flow cells but Flongle flow cells have now been discontinued. The sequencing quality from a Flongle flow cell is directly comparable to that of its larger counterpart, the only difference being sequencing output – a Flongle generates ∼10% of the data a MinION can. The MinION wash-and-reuse method is the replacement for the Flongle, while being much faster at sequencing it is also more reliable given the longer warranty.

## Conclusion

A small, versatile and low-cost setup, ONT metabarcoding can allow for reduced scale studies and open up the possibility of simple low-cost spot-testing for species of interest. With minimal effort, it could also be used as a direct plug-in replacement for many metabarcoding assays previously performed on a MiSeq.

## Acknowledgements

This work was funded by the Environment Agency and Yorkshire Water.

