## Supplementary information for "Oxford nanopore sequencing performs as well as illumina and qPCR for community analysis and species detection"

This contains detailed methods for qPCR and Oxford Nanopore Technologies (ONT) metabarcoding used in this study.

#### Sample collection

2 l water samples, each comprising 5 x 400 ml subsamples, were collected from each site as described in Hänfling et al. (2016). Samples were collected from the bankside using sterile Gosselin™ HDPE plastic bottles (Fisher Scientific UK Ltd, UK) and disposable nitrile gloves (STARLAB, UK). A field blank (2 l molecular grade water [MGW]) was transported alongside samples in insulated coolboxes with ice packs. Coolboxes and ice packs were sterilised with 10% v/v chlorine-based commercial bleach solution (containing ~3% sodium hypochlorite) before use.

#### eDNA capture

Water samples were vacuum-filtered within 24 hrs of collection in a dedicated eDNA facility at the University of Hull (UoH). Surfaces and equipment were sterilised before, during, and after set-up. Surfaces and vacuum pumps were wiped with 10% bleach solution. Non-electrical equipment was immersed in 10% bleach solution for 10 minutes, followed by 5% v/v MicroSol detergent (Anachem), and rinsed with purified water. Each 2 l water sample was filtered through sterile 0.45 μm mixed cellulose ester membrane filters with pads (47 mm diameter; Whatman, GE Healthcare) using Pall/Nalgene filtration units. Two filters were used for each sample and 30 mins allowed for water to pass through each filter, totalling one hour of filtration time per sample. Field blanks were filtered during the last round of filtration for each sample set. Equipment was sterilised after each round of filtration. Filters were removed from pads using sterile tweezers and placed in sterile 5 ml polypropylene screw-cap tubes (Axygen, Fisher Scientific UK Ltd.). Tubes were labelled, placed in gripseal bags, and stored at -20°C until DNA extraction.

#### DNA extraction

DNA extraction was performed in a dedicated eDNA facility at the UoH. As above, all surfaces and equipment were sterilised before, during, and after set-up. DNA extraction followed the Mu-DNA water protocol (Sellers et al. 2018). Briefly, captured DNA was liberated from the filter membranes via bead-milling lysis. The lysate underwent an inhibitor removal step prior to purification with silica membrane EZ-10 DNA Mini Spin Columns (NBS Biologicals) and final elution (100 μl). An extraction blank, consisting only of extraction buffers, was extracted alongside samples for each extraction batch. DNA extracts were then frozen at -20°C until PCR amplification.

### DNA sample quantification and purity

To assess DNA quantity and purity, 2µl of each DNA sample was analysed on a Nanodrop 1000 Spectrophotometer (Thermo Fisher Scientific). Sample purity curves (relative to A260 wavelength absorption) were visually compared to that of pure DNA to ascertain overall sample quality using a custom script in *R* (R Core Team 2024).

### Sequencing preparation

Dedicated rooms were available for pre-PCR and post-PCR processes. Pre-PCR processes were performed in the UoH eDNA facility, which has separate rooms for DNA extraction, and PCR preparation of sensitive environmental samples. PCR reactions were set up in an ultraviolet (UV) and bleach sterilised laminar flow hood. Post-PCR processes were performed in the UoH EvoHull laboratory, which has rooms dedicated to PCR, agarose gel electrophoresis, PCR product purification, library quality control (Qubit, Agilent 2200 TapeStation, real-time quantitative PCR (qPCR)), and sequencing (Illumina MiSeq, Oxford Nanopore Technologies MinION).

### Eel-specific qPCR

qPCR preparation was carried out in a sterile laminar flow hood. Pipettes, racks, and interior surfaces of the laminar flow hood were all wiped with 10% bleach solution then with 70% ethanol. As were all surrounding benchtops. All equipment used in the hood was sterilised with UV light for a minimum of 20 minutes prior to use.

The eel-specific primers, probe and synthetic eel DNA standard used were the same as those used by Weldon et al. (2020). Additionally, a 998 bp synthetic copy of the *Anguilla anguilla* cytochrome b gene with known concentration (gBlock, Integrated DNA Technologies) was used as a standard.

qPCR assays were run on 96-well plates with 12 samples, 7 standards (gBlock) in serial dilution from 7.5 to 7.5 x $10^6$ copies and a negative control (MGW). Standards and negative controls were each run with three replicates. Samples were run with six replicates. Each reaction contained 7.5 µl Taqman Environmental Master Mix 2.0 (Applied Biosystems), 4.75 µl MGW, 0.15 µl probe (100nm), 0.3 µl forward primer (200nm), 0.3 µl reverse primer (200nm) and 2 µl template (either sample, standard or MGW). Plates were sealed with adhesive covers and cycled on a StepOnePlus™ Real-Time PCR System (Applied Biosystems). qPCR was carried out under the following conditions: 50°C for 10 mins, 95°C for 10 mins, 50 cycles of 95°C for 15 s, 59°C for 1 min.

A sample was considered positive if amplification reached the $C_t$ threshold in one or more of the six replicates.

### ONT eDNA metabarcoding

Libraries were prepared for sequencing using a tagged metabarcoding workflow based on that of ONTbarcoder (Srivathsan et al. 2021). Multiplex Identification (MID) tags (unique

13-nucleotide sequences) were incorporated to the 5’ end of the forward primer. Reverse primers remained untagged as ONT sequencing is not paired-end, so a single MID tag can be used to identify a sequencing read successfully. DNA extracts were PCR-amplified using vertebrate-specific primers that target a 106 bp fragment of the mitochondrial 12S ribosomal RNA (rRNA) region in vertebrates (Riaz et al. 2011, Kelly et al. 2014). The primers were modified for the present study to include the MID tags.

#### Library preparation

During PCR, samples were processed in a single batch of 11 samples, one field blank, one negative control (MGW) and one positive control. The PCR positive control was zebra mbuna (*Maylandia zebra*) DNA (0.05 ng/µl). *M. zebra* is an exotic cichlid which is not found in UK freshwater habitats. PCR was performed in triplicate for each sample/control to combat stochasticity arising from low target DNA concentrations. PCR replicates for each sample/control had the same tag combination. Eight-strip PCR tubes with individually attached lids were used for PCR reactions. PCR reactions were performed in 25 µl volumes, consisting of: 12.5 µl of Q5® High-Fidelity 2x Master Mix (New England Biolabs), 0.5 µl of Thermo Scientific Bovine Serum Albumin (Fisher Scientific UK Ltd.), 7 µl of MGW (Fisher Scientific UK Ltd.), 1.5 µl of each 10 µM primer, and 2 µl of template DNA. PCR was performed on an Applied Biosystems Veriti Thermal Cycler (Life Technologies) with the following thermocycling profile: 98°C for 5 mins, 35 cycles of 98°C for 10 s, 58°C for 20 s and 72°C for 30 s, and a final stage of 72°C for 7 mins then held at 4°C.

PCR products were stored at 4°C until PCR technical replicates for each sample/control were pooled. 2 µl of each pooled PCR product was visualised on 1.5% agarose gels. PCR products were deemed positive where there was amplification at the expected fragment size ~ 160 bp (106 + 50 bp for primers and MID tags). PCR products were stored at 4°C until they were pooled according to band strength on gel (no/very faint band = 20 µl, faint band = 15 µl, bright band = 10 µl, very bright band = 5 µl) (Alberdi et al. 2018) to create a single library for size selection bead purification (Rohland & Reich 2012). A ratio of 0.9x bead solution to 100 µl of library was used for purification. Eluted DNA (50 µl) was stored at 4°C until final sequencing preparation with the relevant ONT Sequencing Kit.

Final sequencing preparation followed the ONT Ligation Sequencing Kit V14 (SQK-LSK114). It is important to note that the short fragments used in our study need to have the included Ampure XP beads ratios adjusted to a 0.9x to accommodate them. If the protocol is followed exactly, there is a considerable loss of expected product. Final libraries were quantified on a Qubit 3.0 fluorometer using a dsDNA HS Assay Kit (Invitrogen). To generate high output simplex data, the final library was loaded at 35-50 fmol for MinION sequencing. Sequencing was performed without basecalling and a minimum read length of 20 bp for 14 hours on a MinION flow cell.

### ONT Bioinformatics

#### Basecalling and sample demultiplexing

POD5 files were basecalled with *Dorado basecaller* version 0.6.2 (Oxford Nanopore Technologies) (https://github.com/nanoporetech/dorado), using the super-accurate basecaller (SUP) with a minimum required quality score of 7 per read. Final libraries were output as fastq format. Library sequence reads were further demultiplexed to sample using a custom Python script.

#### Reference database creation

A curated UK vertebrate reference sequences database (Harper et al. 2020) was updated and used for this study. The reference database was indexed with *Minimap2* (version 2.28) (Li 2018).

#### Taxonomic assignment

Quality control of raw reads (average quality phred score of Q12) was performed using *fastp* (Chen et al. 2018). Primers were removed by trimming the start and end of each read by 18 bp. Reads were cropped to a maximum length of 110 bp and reads shorter than 80 bp were discarded. Redundant sequences were removed by clustering at 98% read identity (--cluster_fast) in *VSEARCH* (Rognes et al. 2016). Reads were further clustered (--cluster_unoise) to remove redundancies due to sequencing errors (retaining all cluster sizes).

*Minimap2* was used to map the final clustered reads to the reference database (see Reference database creation). Reads were aligned to the indexed database with *Minimap2* using short-read alignment heuristics with 10 secondary alignments returned per query. Taxonomic lineages were assigned to all reference sequences mapped to reads. Taxonomic identity was assigned using a custom majority lowest common ancestor (MLCA) approach based on a minimum mapping quality of 90%. Of these filtered hits, 80% of unique taxonomic lineages therein had to agree at descending taxonomic rank (domain, phylum, class, order, family, genus, species) for it to be assigned a taxonomic identity. If a query had a single result it was assigned directly to this taxon only if it met all MLCA criteria. Lowest taxonomic rank was to species and assignments higher than order were classed as unassigned.

Following taxonomic assignment a noise threshold of 0.1% was applied to remove low frequency reads (Hänfling et al. 2016). Most data were assigned to the species level, but as the molecular marker used here cannot distinguish reliably between some species they are grouped under the lowest taxonomic level possible. European perch (*Perca fluviatilis*) and zander (*Zander lucioperca*), could only be assigned to family level, (Percidae). Additionally, All water bird species (ducks, geese and swans) were assigned to family (Anatidae), gulls to family (Laridae), thrushes and blackbirds to genus (Turdus). All remaining assignments to taxonomic levels higher than order were excluded from the analysis. Finally, reads assigned to positive controls, reads which could not be assigned to any taxon and samples with no taxonomically assignable reads were also excluded from the analysis.

### Supplementary data

**Table S1.** qPCR results summary for Manvers Lake.

| Site name | No. positive samples | Mean $C_t$ |
| --- | --- | --- |
| MAN00 | 3 | 34.77968979 |
| MAN01 | 0 | NA |
| MAN02 | 0 | NA |
| MAN03 | 4 | 34.87379456 |
| MAN04 | 1 | 34.54570389 |
| MAN05 | 0 | NA |
| MAN06 | 1 | 34.41213989 |
| MAN07 | 1 | 38.27050781 |
| MAN08 | 0 | NA |
| PUMP | 1 | 38.9462204 |
| DEARNE | 0 | NA |

### Setup cost for in-house analysis

Based on recent quotes, the initial setup cost for MiSeq sequencing is relatively high; Illumina MiSeq sequencer: £90,000 and a yearly basic service plan: £7,000 (Illumina). In contrast, ONT offers a MinION starter kit (a MinION Mk1D sequencer, five MinION flow cells and a sequencing kit) for £4,025 (Oxford Nanopore Technologies Ltd., UK). Additionally, a high performance laptop with CUDA capable GPU is required; ~£2,000 (PC Specialist, UK) for basecalling sequencing data. All platforms do offer optional paid professional training. All prices given exclude VAT.

An initial ONT sequencing setup is around £6,000, making it the lowest priced of any of the platforms used in this study. This assumes there is an existing laboratory with required equipment. The total cost of sequencing depends on the number of samples and the size of the flow cell used (MinION or Flongle). Additionally, larger sample sizes take more time to process during sequencing preparation. Aside from major consumables, such as flow cells, it is worth noting that PCR forms a significant cost in metabarcoding at ~£3 in consumables per sample.

Illumina sequencing is also provided commercially by companies, such as NovoGene (Cambridge, UK), and can deliver custom metabarcoding for ~£850 (excluding VAT) for 20 samples. The waiting times for data are longer, as DNA samples have to be shipped to the company for preparation and sequencing. But, if sample quality guidelines are followed, any technical issues that may arise during the process are dealt with and covered by the company.
